# Single-Cell Atlas Integration through Batch-Invariant Representation Learning

**DOI:** 10.64898/2026.12.17.773713

**Authors:** Guan-Ting Liu, Ying-Hsin Hsiao, Joyce Tzu-Yu Liu

## Abstract

Advances in single-cell RNA sequencing (scRNA-seq) technology have made it possible to characterize cellular heterogeneity across human tissues, facilitating the construction of large-scale cell atlases such as the Human Cell Atlas. Building such atlases requires curating and integrating single-cell RNA-sequencing datasets from different laboratories and sequencing platforms. These technical differences may introduce batch-associated variation that could obscure biologically meaningful signals. However, existing computational methods remain limited in their ability to balance biological conservation and batch correction during cell atlas integration. We developed scAIR, a multi-objective Transformer-based integration framework. scAIR supports two encoder architectures: a lightweight simple Transformer and a pretrained scGPT encoder. scAIR outperformed the compared supervised methods in overall integration score on three benchmark datasets. Furthermore, scAIR enables large-scale cell atlas integration, constructing a unified representation of 584,944 cells across 166 batches from the Human Lung Cell Atlas core dataset.

## 1 Introduction

Single-cell omics technologies have rapidly advanced over the past decade, allowing us to explore cell states, identities, and functions at higher resolution [1, 2]. In particular, single-cell RNA sequencing (scRNA-seq) has become a powerful tool for deciphering complex cellular heterogeneity [3, 4]. In contrast to bulk RNA sequencing, which measures averaged gene expression across cell populations, scRNA-seq captures transcriptomic profiles at the single-cell level and enables the investigation of complex cellular regulatory mechanisms [5, 6]. Accordingly, scRNA-seq can be used to identify rare cell populations and transient cellular states [7, 8], characterize dynamic cellular state transitions during development and differentiation [9], reveal the cellular composition and heterogeneity of complex tissues [10, 11], and identify cellular states associated with therapeutic responses [12]. As single-cell datasets have increased in scale and diversity, the construction of cell atlases has also expanded rapidly, including the Human Cell Atlas [13], an international project that aims to produce a comprehensive reference map of cells in human tissues and organs based on the transcriptomic profiles of millions of cells.

However, constructing large-scale cell atlases requires integrating heterogeneous scRNA-seq datasets generated across experimental batches, laboratories, sequencing platforms, and time points [14, 15]. These technical factors can introduce systematic variation, commonly referred to as batch effects, leading to systematic differences in gene expression distributions across batches [16, 15]. Consequently, cells with similar biological identities may be separated according to their batch of origin rather than their underlying biological characteristics [14]. Such technical variation can obscure meaningful biological signals and hinder downstream analyses [16, 15]. Therefore, effective integration methods are essential for reducing batch-associated variation while preserving biologically meaningful information during cell atlas construction [15].

To address batch effects in scRNA-seq data, a variety of computational integration methods have been developed. Conventional approaches such as mutual nearest neighbors (MNN) [14], Scanorama [17], and Harmony [18] aim to align cells by identifying shared cellular structures or correcting batch-associated variation in a common representation. MNN identifies mutual nearest-neighbor cell pairs across batches and uses them to estimate batch-correction vectors [14], whereas Scanorama identifies shared cell populations across multiple datasets to construct an integrated representation [17]. Harmony iteratively performs soft clustering with a diversity penalty to promote the mixing of cells from different batches within clusters, followed by linear correction of batch-associated variation in the low-dimensional embedding space [18]. Recent advances in deep learning have enabled unsupervised scRNA-seq integration through nonlinear representation learning. scVI employs a variational autoencoder to model gene expression while accounting for batch effects [19], whereas scDML leverages clustering and cross-batch nearest neighbors for deep metric learning [20]. scDREAMER combines variational autoencoding with adversarial batch classification to learn batch-invariant representations [21], while scCobra incorporates contrastive learning and domain adaptation [22].

Although unsupervised methods can effectively integrate heterogeneous scRNA-seq datasets, cell atlas construction also involves organizing the integrated data into a reference map that reflects known cellular identities and relationships. Cell-type annotations provide prior biological information that can guide integration and help preserve cellular identities in the resulting representation [15, 23, 24]. Supervised and semi-supervised integration methods incorporate this information into representation learning through different strategies. For example, scANVI extends scVI by incorporating cell-type annotations into a semi-supervised generative model [25], whereas scPoli introduces cell-type prototypes to preserve cellular identity across datasets [24]. scDREAMER-SUP further incorporates cell-type supervision into deep representation learning for single-cell integration [21].

Despite advances in single-cell integration, learning a shared representation that reduces batch-associated variation while preserving biologically meaningful cellular identities remains challenging [15, 21]. Here, we introduce Single-Cell Atlas Integration through Batch-Invariant Representation Learning (scAIR), a Transformer-based integration framework supporting both supervised and unsupervised training. In the supervised setting, scAIR jointly optimizes classification, reconstruction, contrastive, and adversarial objectives to preserve cell-type structure while suppressing batch-associated variation. In the unsupervised setting, we replace classification and supervised contrastive learning with a cycle-consistency objective to encourage consistent cell representations across different batch conditions. We further incorporated a pretrained scGPT encoder to leverage biological knowledge learned from large-scale single-cell transcriptomic data [26]. We benchmarked scAIR against representative state-of-the-art supervised and unsupervised integration methods on the lung, immune, and pancreas datasets [15]. The scGPT-based scAIR supervised configuration achieved the highest overall integration scores among the compared supervised methods across all three datasets, while the unsupervised configuration achieved competitive performance against existing state-of-the-art methods. We further applied scAIR to the Human Lung Cell Atlas (HLCA) core dataset [23], comprising 584,944 cells across 166 batches, to construct an integrated cell atlas. scAIR outperformed the compared methods in overall integration performance, supporting the applicability of scAIR to large-scale cell atlas construction.

## 2 Materials and methods

### 2.1 Datasets

In this study, we used three human scRNA-seq benchmark datasets from the scIB benchmark paper [15], including the lung, immune, and pancreas datasets. The lung atlas dataset [15, 27], which consists of 16 batches, 17 cell types, and 32,472 cells with 15,148 genes, was collected from three laboratories and generated using the Drop-seq and 10X Chromium platforms. The immune atlas dataset, which contains 10 batches, 16 cell types, and 33,506 cells with 12,303 genes, was assembled from multiple bone marrow and peripheral blood scRNA-seq datasets [28, 29, 30, 31, 32]. These datasets were generated using several sequencing platforms, including 10x Genomics, 10x Genomics (v.2), 10x Genomics (v.3), and Smart-seq2. The pancreas dataset comprises 16,382 cells with 18,771 genes across 9 batches and 14 cell types, and was curated from six public human pancreas scRNA-seq datasets (GSE81076 [33], GSE85241 [34], GSE86469 [35], E-MTAB-5061 [36], GSE84133 [37], and GSE81608 [38]) generated using multiple sequencing platforms. For all three datasets, we used the batch labels and cell-type annotations provided by the scIB benchmark [15]. Cell-type annotations were used for supervised training and evaluation; in the unsupervised setting, they were used only for evaluation.

To assess large-scale integration, we used the core dataset of the Human Lung Cell Atlas (HLCA) [23], which contains 584,944 cells from 166 batches across 11 studies (14 datasets), representing a large and heterogeneous collection of human respiratory single-cell transcriptomic data. For this experiment, we used sample-level batch labels (samples, 166 batches) and the finest available consensus cell-type annotations (ann_finest_level, 61 cell types) for scAIR model training.

### 2.2 Model architecture

scAIR supports two alternative encoder architectures: a lightweight Transformer trained from scratch (Simple Transformer) and a pretrained scGPT encoder (Fig. 1a). For each cell, the selected HVGs and their corresponding binned expression values were mapped to gene and value embeddings and combined as input to the encoder. A special `<cls>` token was added to the input sequence to aggregate gene-level information into a cell representation, which serves as the shared latent representation for downstream learning objectives [26]. Detailed encoder architectures are described in Supplementary Methods.

**Figure 1:**
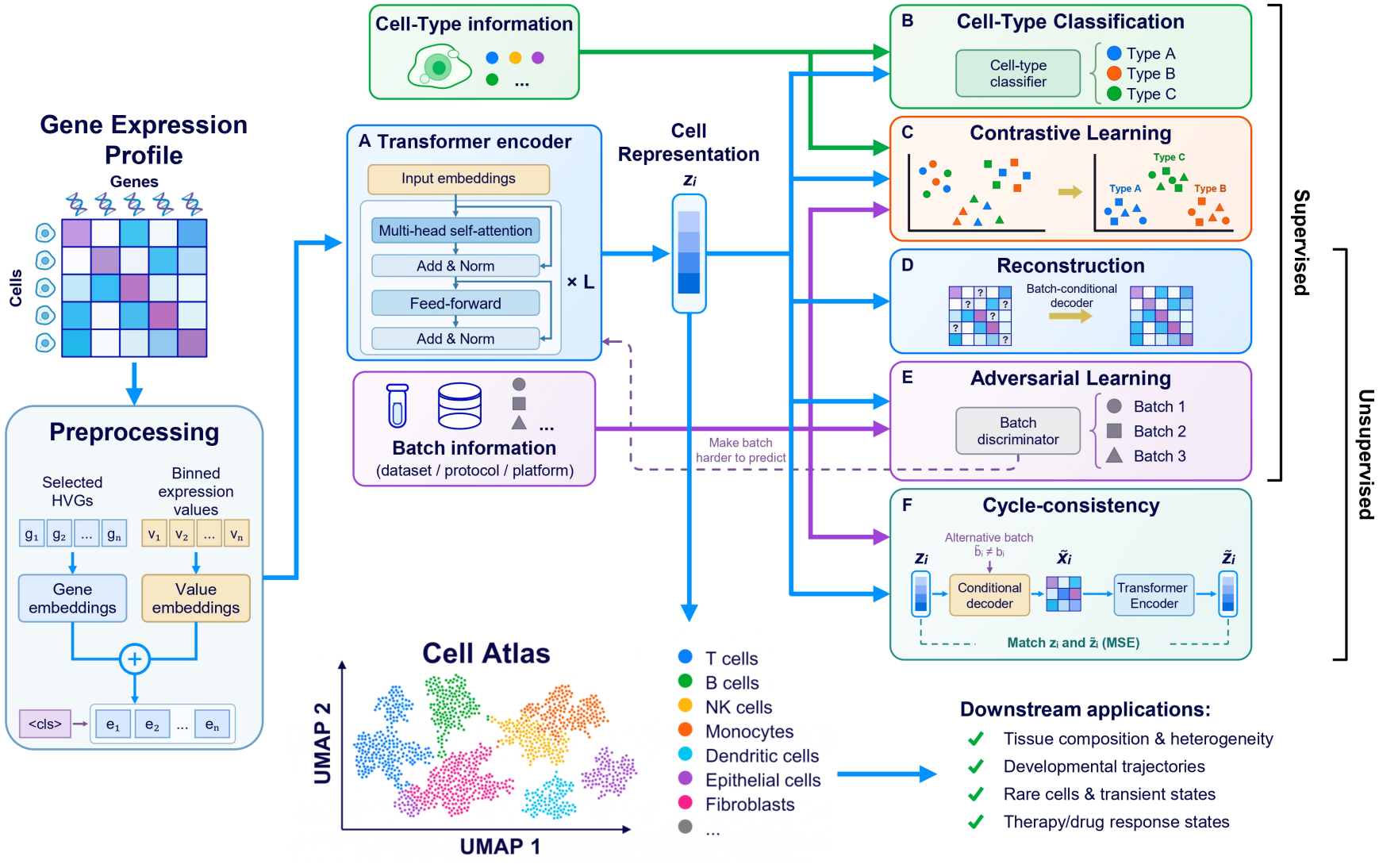
Overview of the scAIR model for single-cell atlas integration. (A) Transformer encoder. After preprocessing, gene expression profiles are converted into input embeddings and processed by either a Simple Transformer or a pretrained scGPT encoder to obtain the cell representation **z**_*i*_. (B) Cell-type classification. A classifier predicts cell-type labels from the cell representations to preserve cell-type discriminative information. (C) Contrastive learning. A supervised multi-positive contrastive objective aligns cells of the same type across different batches while separating cells of different types. (D) Reconstruction. A batch-conditional decoder reconstructs masked gene-expression values using the cell representations and corresponding batch information to retain transcriptomic information. (E) Adversarial learning. A batch discriminator is trained adversarially with the encoder to reduce batch-predictive information in the cell representations. (F) Cycle-consistency. In the unsupervised setting, the expression profile of a cell is reconstructed under an alternative batch condition and re-encoded to obtain a new representation 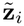. Minimizing the distance between **z**_*i*_ and 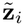 encourages the preservation of cell-specific biological information across different batch conditions. The resulting cell representations are used to construct an integrated cell atlas for downstream single-cell analyses.

The encoded cell representation is jointly optimized through four complementary objectives: classification, reconstruction, contrastive, and adversarial learning. The classification loss preserves cell-type discriminative information (Fig. 1b), while the reconstruction loss is used to retain biologically relevant transcriptomic information in the latent representation (Fig. 1d). The contrastive loss aligns cells of the same type across different batches while separating cells of different types, thereby helping preserve cell-type-specific biological structure during batch correction (Fig. 1c). In parallel, the adversarial loss suppresses batch-related information in the latent space (Fig. 1e). Together, these objectives help the model learn cell representations that preserve biological identity while reducing batch-associated variation.

#### 2.2.1 Classification loss

We introduce a classifier in the latent space to preserve the cell-type structure of the encoded cell representations (Fig. 1b). The classifier takes the latent representation **z**_*i*_ as input and predicts the cell-type label of cell *i*. By optimizing the classifier together with the encoder, the classification objective helps the encoder retain cell type separation in the latent representations. Let *C*_*ψ*_ denote the classifier with parameters *ψ*. Its output is converted into a probability distribution over *K* cell types:

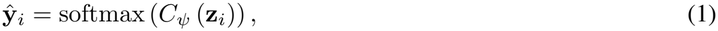

where **ŷ**_*i*_ ∈ [0, 1]^*K*^ denotes the predicted probability distribution over the *K* cell types for cell *i*, satisfying 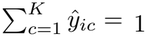. Specifically, **ŷ**_*i*_ = [*ŷ*_*i*1_, …, *ŷ*_*iK*_], where *ŷ*_*ic*_ denotes the predicted probability that cell *i* belongs to cell type *c*.

The classification objective minimizes the cross-entropy between the predicted probabilities and the annotated cell-type labels:

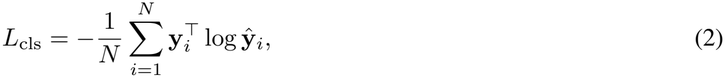

where **y**_*i*_ ∈ {0, 1}^*K*^ is the one-hot encoded ground-truth cell-type label, and *N* is the number of cells in the mini-batch.

#### 2.2.2 Reconstruction loss

We employ a masked reconstruction objective to preserve gene-expression information in the latent representation and capture batch-specific expression patterns through learnable batch embeddings (Fig. 1d). By predicting the masked expression values from the observed genes, the reconstruction task also promotes the learning of dependencies between genes that characterize the underlying cellular information.

Let **x**_*i*_ ∈ ℝ^*G*^ denote the expression profile of cell *i*, where *G* is the number of genes. A subset of gene-expression values is masked to obtain 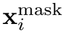. The masked expression profile is passed through the encoder to obtain the original latent representation:

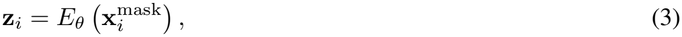

where *E*_*θ*_ denotes the encoder with parameters *θ*. The decoder aims to reconstruct the original expression profile from the latent representation. To account for batch-associated variation, the decoder uses the corresponding learnable batch embedding to reconstruct the original expression profile. Let **e**_*k*_ denote the learnable embedding associated with batch *k*. For cell *i*, the reconstructed expression profile is given by

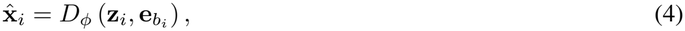

where *D*_*ϕ*_ denotes the batch-conditional decoder with parameters *ϕ, b*_*i*_ is the batch label of cell *i*, and 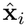 is the expression profile reconstructed under the original batch condition.

Let ℳ_*i*_ denote the set of masked gene indices for cell *i*. The reconstruction objective is defined as the mean squared error between the original and reconstructed expression values, computed only at the masked gene positions:

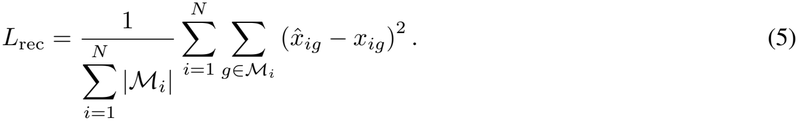

where *x*_*ig*_ and 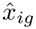 denote the original and reconstructed expression values of gene *g* in cell *i*, respectively, and *N* is the number of cells in the mini-batch.

By restricting the mean squared error of the reconstruction to masked gene positions, the model learns to recover the missing expression values from the observed genes and the latent cell representation. Meanwhile, the decoder learns batch-associated expression patterns through the batch embeddings and uses them to reconstruct the expression profile expected under the corresponding batch condition.

#### 2.2.3 Contrastive loss

We employ a supervised multi-positive contrastive loss to align cells of the same type across batches while preserving the separation between different cell types [39, 40, 41, 42] (Fig. 1c). Specifically, cells with the same cell-type label but originating from different batches are treated as positive samples, denoted by *P*(*i*), whereas cells with different cell-type labels are treated as negative samples, denoted by *N*(*i*). The intuition is that cells of the same cell type should exhibit a shared representation across batches. By minimizing the contrastive loss, the representations of same-type cells from different batches are pulled closer together, whereas those of cells of different types are pushed apart.

For each cell *i* in the current mini-batch, the positive set is defined as

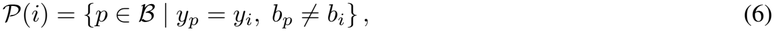

whereas the negative set is defined as

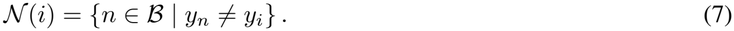

Here, ℬ denotes the set of cells in the current mini-batch, while *y*_*i*_ and *b*_*i*_ denote the cell-type and batch labels of cell *i*, respectively. Let **z**_*i*_ denote the latent representation of cell *i*. The cosine similarity between two latent representations is defined as

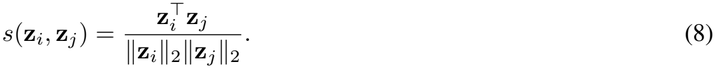

We adapt the decoupled contrastive learning (DCL) loss [42] to a supervised multi-positive setting. For each cell *i*, the loss is defined as

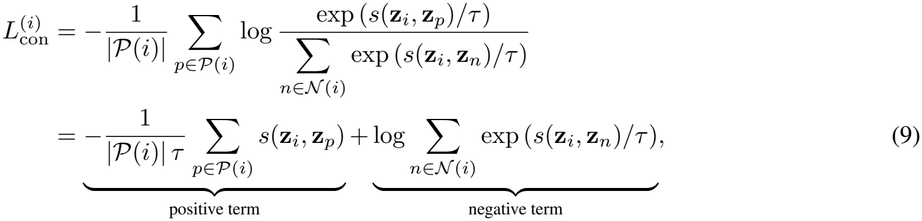

where *τ* is the temperature parameter. The contrastive loss is averaged over the mini-batch as follows:

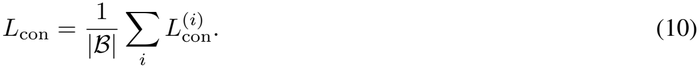

#### 2.2.4 Adversarial loss

To further improve batch integration, we introduce an adversarial loss to discourage batch-predictive information in latent representations across batches [43] (Fig. 1e). Let *G*_*ω*_ denote a batch discriminator with parameters *ω*, which predicts the batch label of cell *i* from its latent representation **z**_*i*_. The adversarial loss is computed as the cross-entropy between the predicted batch probabilities and true batch labels:

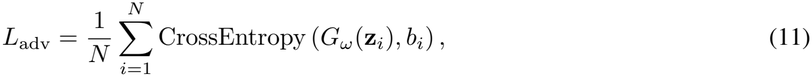

where *b*_*i*_ is the batch label of cell *i*, and *N* is the number of cells in the mini-batch.

The discriminator minimizes this loss to improve batch prediction, while the encoder maximizes it to reduce batch-discriminative information in the latent space. This opposing optimization encourages cell representations that are less informative of batch origin.

#### 2.2.5 Cycle-consistency loss

The cycle-consistency loss aims to preserve the representation of an individual cell across different batch conditions in our unsupervised setting (Fig. 1f) [44, 45, 46]. Unlike the contrastive loss, which aligns or separates the representations of different cells according to their cell-type labels, the cycle-consistency loss operates on different representations of the same cell. Given the original latent representation **z**_*i*_, the decoder reconstructs the expression profile of the same cell under an alternative batch condition. The reconstructed expression profile is then re-encoded to obtain 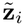. By minimizing the distance between 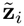 and **z**_*i*_, the cycle-consistency loss encourages the encoder to preserve cell-specific biological information across different batch conditions.

For each cell *i*, we first sample an alternative batch condition 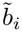 from a distance-based distribution defined over the learned batch embeddings. Let **e**_*k*_ denote the learnable embedding of batch *k*. The Euclidean distance between the embeddings of the original batch *b*_*i*_ and a candidate batch *k* is defined as

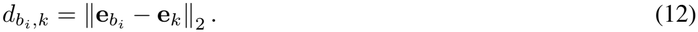

The sampling probability is then given by

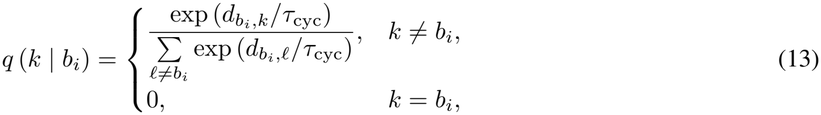

where *τ*_cyc_ is the sampling temperature that controls the sharpness of the distribution, set to 1 by default. The alternative batch condition is then sampled as

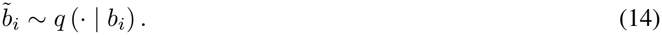

Because the sampling probability increases with the embedding distance, batches that are farther from the original batch in the learned embedding space are sampled more frequently. This exposes the model to more diverse alternative batch conditions during training.

Given the sampled batch condition 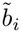, the batch-conditional decoder *D*_*ϕ*_ reconstructs the expression profile of cell *i* under the alternative batch condition using the original latent representation **z**_*i*_ and the corresponding batch embedding 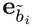 :

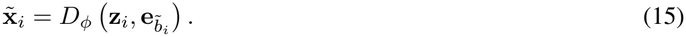

After binning, the generated expression profile is passed through the encoder to obtain

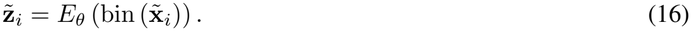

The resulting representation 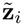 represents the same cell after its expression profile has been reconstructed under the alternative batch condition 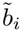.

The cycle-consistency loss is defined as the mean squared error between **z**_*i*_ and 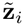, averaged over all *N* cells in the mini-batch:

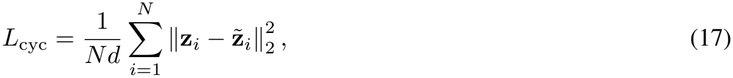

where *d* denotes the dimensionality of the latent representation.

### 2.3 Training strategy

scAIR supports supervised and unsupervised training, depending on the availability of cell-type annotations. In the supervised setting, classification and contrastive learning use these annotations to guide representation learning. In the unsupervised setting, these objectives are replaced by cycle consistency, while reconstruction and adversarial learning are retained. Both settings use staged training to establish an initial representation before progressively introducing adversarial batch alignment.

#### 2.3.1 Supervised training strategy

In the supervised setting, we jointly optimize the classification, reconstruction, contrastive, and adversarial objectives.

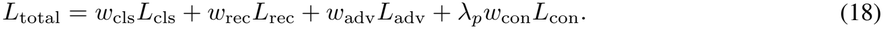

where *w*_cls_, *w*_recons_, *w*_adv_, and *w*_con_ are the weights of the corresponding objectives, and *λ*_*p*_ is a warm-up scheduling coefficient.

To stabilize the training process, the encoder is initially optimized using the classification and reconstruction objectives for the first few epochs, allowing the model to first learn cell type structure and preserve gene expression information before introducing the batch integration objectives. During this initial training phase, *λ*_*p*_ is set to zero. Therefore, the contrastive loss does not contribute to encoder optimization, and no adversarial gradient is propagated from the batch discriminator to the encoder. The batch discriminator itself remains trainable during this phase.

After the initial training phase, the batch-integration objectives are introduced using a warm-up schedule adapted from domain-adversarial training [43]. The coefficient *λ*_*p*_ is defined as follows:

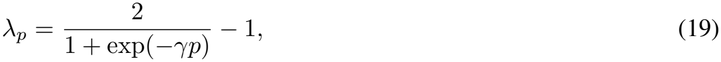

where *p* ∈ [0, 1] denotes the normalized training progress after the initial training phase, and *γ* controls the steepness of the increase in *λ*_*p*_.

For adversarial learning, the cell representation **z**_*i*_ passes through a gradient reversal layer (GRL) before entering the batch discriminator [43]. The GRL leaves **z**_*i*_ unchanged during the forward pass, while reversing and scaling the gradient propagated to the encoder by *−λ*_*p*_ during backpropagation.

As training progresses, *λ*_*p*_ gradually increases from zero to one. It directly scales the contribution of the contrastive loss in the overall objective while controlling the strength of the reversed adversarial gradient through the GRL, thereby progressively increasing the strength of batch integration during training.

#### 2.3.2 Unsupervised training strategy

In the unsupervised setting, cell type annotations were not used during model optimization. Accordingly, the classification loss and supervised contrastive loss were excluded. The reconstruction loss was retained to preserve transcriptomic information, while the adversarial loss was retained to reduce batch effects. In addition, the cyclic-consistency loss was introduced to preserve cell-specific biological information across different batch conditions. The overall training objective is defined as follows:

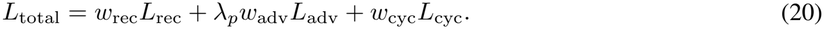

where *w*_reoncs_, *w*_adv_, and *w*_cyc_ are the weights of the corresponding objectives. Training begins with a reconstruction-only phase to establish an initial expression representation. The cycle-consistency objective is subsequently activated with a fixed weight *w*_cyc_, encouraging stability of cell representations across alternative batch conditions. During the first *E*_*w*_ epochs, the adversarial loss was disabled. In the following *E*_*r*_ epochs, aligned with the supervised training strategy, the contribution of the adversarial loss was gradually increased by the warm-up schedule adapted from domain-adversarial training. In the remainder of the training, the adversarial loss reaches its full weight *w*_adv_ as *λ*_adv_(*e*)=1

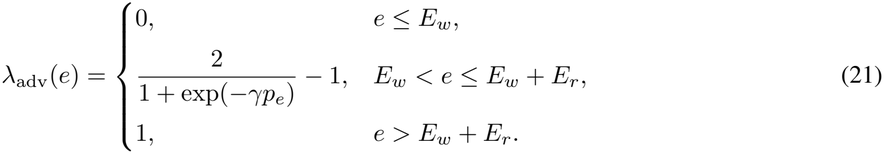

## 3 Results

### 3.1 Comparison with existing supervised integration methods

We compared scAIR with scANVI [25], scPoli [24], and scDREAMER-SUP [21] on the lung, immune, and pancreas benchmark datasets [15]. We evaluated integration performance in terms of biological conservation and batch correction, measured by ASW_label_ [15] and BRAS [47], respectively. The overall integration score was defined as the average sum of ASW_label_ and BRAS across five folds.

Using the Simple Transformer encoder with classification, reconstruction, contrastive, and adversarial objectives, scAIR achieved higher overall integration scores than the compared methods on the lung and immune datasets, reaching 1.539 and 1.579, respectively. These improvements were mainly associated with higher ASW_label_ scores, indicating better biological conservation while maintaining comparable batch correction performance. On the pancreas dataset, the model achieved an overall integration score of 1.605, slightly lower than scDREAMER-SUP (1.644).

We next replaced the Simple Transformer encoder with the pretrained scGPT foundation model while retaining the same four objectives. This substantially improved the overall integration score across all three datasets, especially on the pancreas dataset. These improvements were primarily driven by better biological conservation, with ASW_label_ increasing from 0.730 to 0.839, 0.790 to 0.868, and 0.793 to 0.907 on the lung, immune, and pancreas datasets, respectively. In contrast, BRAS remained relatively stable. Together, these results suggest that the pretrained scGPT encoder provides a more biologically informed representation, which may be attributed to prior biological knowledge acquired through large-scale pretraining.

With the pretrained scGPT encoder, our model achieved the highest overall integration scores among the compared supervised methods across all three datasets (Table 2; Fig. 2c). The overall scores reached 1.618, 1.669, and 1.730 on the lung, immune, and pancreas datasets, respectively. Our model also achieved the highest ASW_label_ scores on the lung and immune datasets, while maintaining comparable BRAS values (Fig. 2a,b). Overall, these results indicate that the proposed multi-objective learning framework is effective even with a simple Transformer encoder, while incorporating the pretrained scGPT encoder further improves integration performance across the benchmark datasets.

**Table 1:** Summary of human scRNA-seq datasets [15, 23].

| **Dataset** | **Batches** | **Cell types** | **Cells** | **Genes** |
|---|---|---|---|---|
| Lung | 16 | 17 | 32,472 | 15,148 |
| Immune | 10 | 16 | 33,506 | 12,303 |
| Pancreas | 9 | 14 | 16,382 | 18,771 |
| HLCA core | 166 | 61 | 584,944 | 27,402 |

**Table 2:** Comparison of integration performance on the lung, immune, and pancreas datasets. Benchmark integration scores (mean ± std across five folds). Within each setting, bold and underline denote the best and second-best scores, respectively.

|  | Lung |  |  | Immune |  |  | Pancreas |  |  |
| Method | ASW<sub>label</sub> | BRAS | Overall | ASW<sub>label</sub> | BRAS | Overall | ASW<sub>label</sub> | BRAS | Overall |
|---|---|---|---|---|---|---|---|---|---|
| *Supervised* |  |  |  |  |  |  |  |  |  |
| scDREAMER-SUP | 0.723 ± 0.008 | 0.800 ± 0.019 | 1.523 ± 0.016 | 0.743 ± 0.007 | 0.778 ± 0.019 | 1.520 ± 0.020 | 0.851 ± 0.026 | 0.793 ± 0.031 | 1.644 ± 0.024 |
| scPoli | 0.735 ± 0.021 | 0.619 ± 0.041 | 1.354 ± 0.021 | 0.700 ± 0.015 | 0.644 ± 0.034 | 1.344 ± 0.032 | **0.916 ± 0.017** | 0.653 ± 0.046 | 1.568 ± 0.052 |
| scANVI | 0.681 ± 0.020 | 0.763 ± 0.017 | 1.444 ± 0.013 | 0.711 ± 0.019 | 0.734 ± 0.023 | 1.444 ± 0.006 | 0.756 ± 0.027 | 0.713 ± 0.039 | 1.468 ± 0.030 |
| Simple Transformer-based scAIR | 0.730 ± 0.034 | **0.810 ± 0.021** | 1.539 ± 0.027 | 0.790 ± 0.042 | 0.789 ± 0.032 | 1.579 ± 0.043 | 0.793 ± 0.053 | 0.812 ± 0.025 | 1.605 ± 0.046 |
| scGPT-based scAIR | **0.839 ± 0.012** | 0.779 ± 0.026 | **1.618 ± 0.015** | **0.868 ± 0.014** | **0.801 ± 0.018** | **1.669 ± 0.023** | 0.907 ± 0.023 | **0.823 ± 0.031** | **1.730 ± 0.027** |
| *Unsupervised* |  |  |  |  |  |  |  |  |  |
| scCobra | 0.568 ± 0.006 | 0.732 ± 0.010 | 1.300 ± 0.009 | 0.597 ± 0.016 | 0.668 ± 0.021 | 1.266 ± 0.013 | 0.693 ± 0.003 | 0.711 ± 0.017 | 1.404 ± 0.018 |
| scVI | 0.570 ± 0.002 | 0.804 ± 0.006 | 1.374 ± 0.006 | 0.576 ± 0.006 | 0.779 ± 0.020 | 1.354 ± 0.017 | 0.648 ± 0.028 | 0.733 ± 0.033 | 1.381 ± 0.018 |
| scDML | 0.435 ± 0.017 | **0.868 ± 0.004** | 1.303 ± 0.014 | 0.512 ± 0.022 | 0.743 ± 0.020 | 1.254 ± 0.014 | 0.695 ± 0.020 | 0.748 ± 0.044 | 1.443 ± 0.026 |
| scDREAMER-UNSUP | **0.643 ± 0.005** | 0.764 ± 0.011 | 1.406 ± 0.008 | **0.651 ± 0.010** | 0.744 ± 0.019 | 1.395 ± 0.024 | **0.825 ± 0.022** | 0.767 ± 0.011 | **1.592 ± 0.015** |
| scGPT-based scAIR | 0.631 ± 0.011 | 0.778 ± 0.014 | **1.408 ± 0.004** | 0.627 ± 0.029 | **0.782 ± 0.032** | **1.409 ± 0.013** | 0.767 ± 0.018 | **0.814 ± 0.005** | 1.581 ± 0.020 |

**Figure 2:**
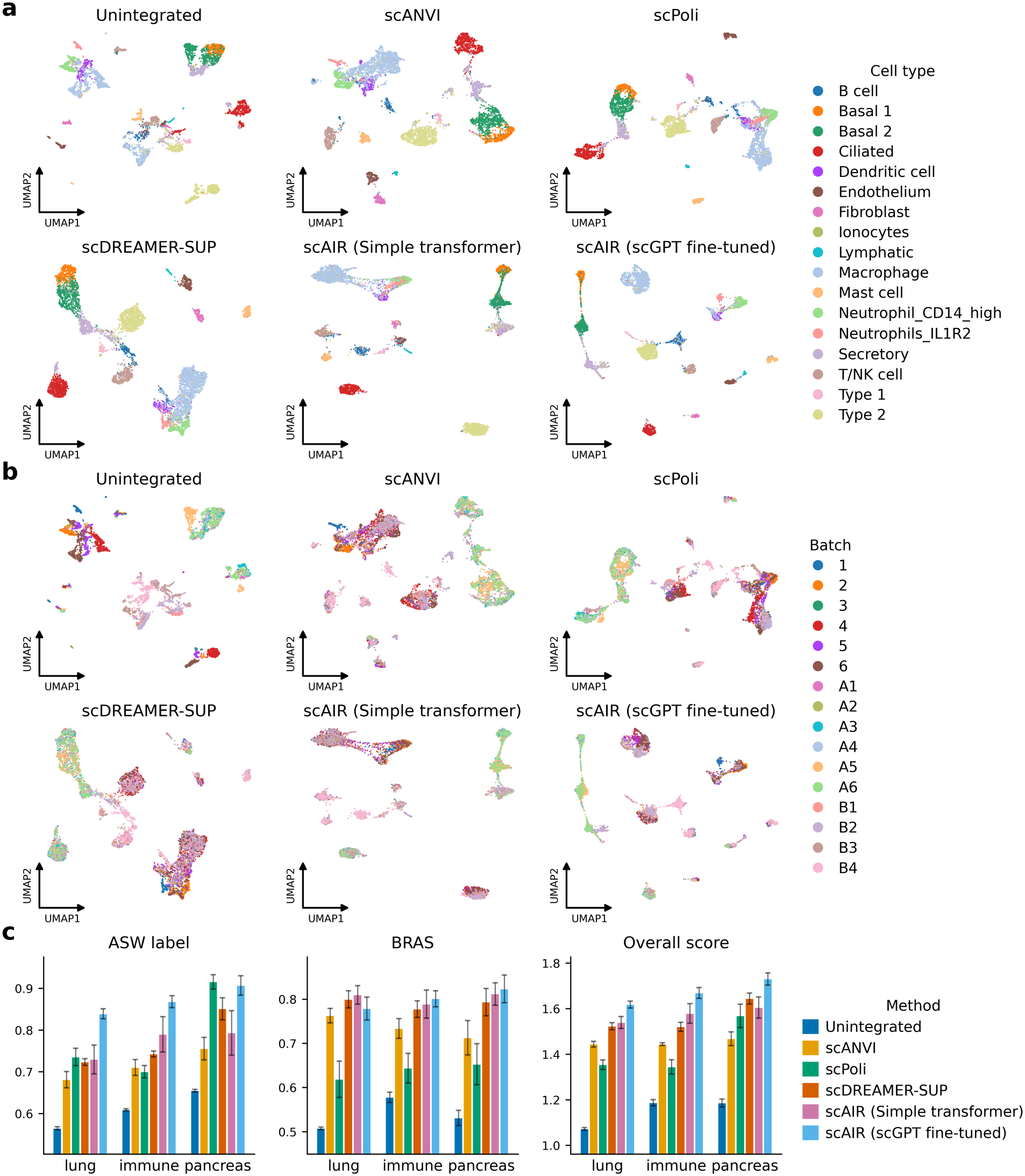
Comparison of scAIR with existing single-cell integration methods. **(a)** UMAP visualizations of the fold 1 test set of the lung dataset, colored by cell type, for the unintegrated data, scANVI, scPoli, scDREAMER-SUP, Simple Transformer-based scAIR, and scGPT-based scAIR. **(b)** Corresponding UMAP visualizations colored by batch. **(c)** Quantitative comparison of integration performance on the lung, immune, and pancreas datasets using ASW_label_, BRAS, and the overall integration score. Bars and error bars represent the mean and standard deviation across five folds, respectively.

**Figure 3:**
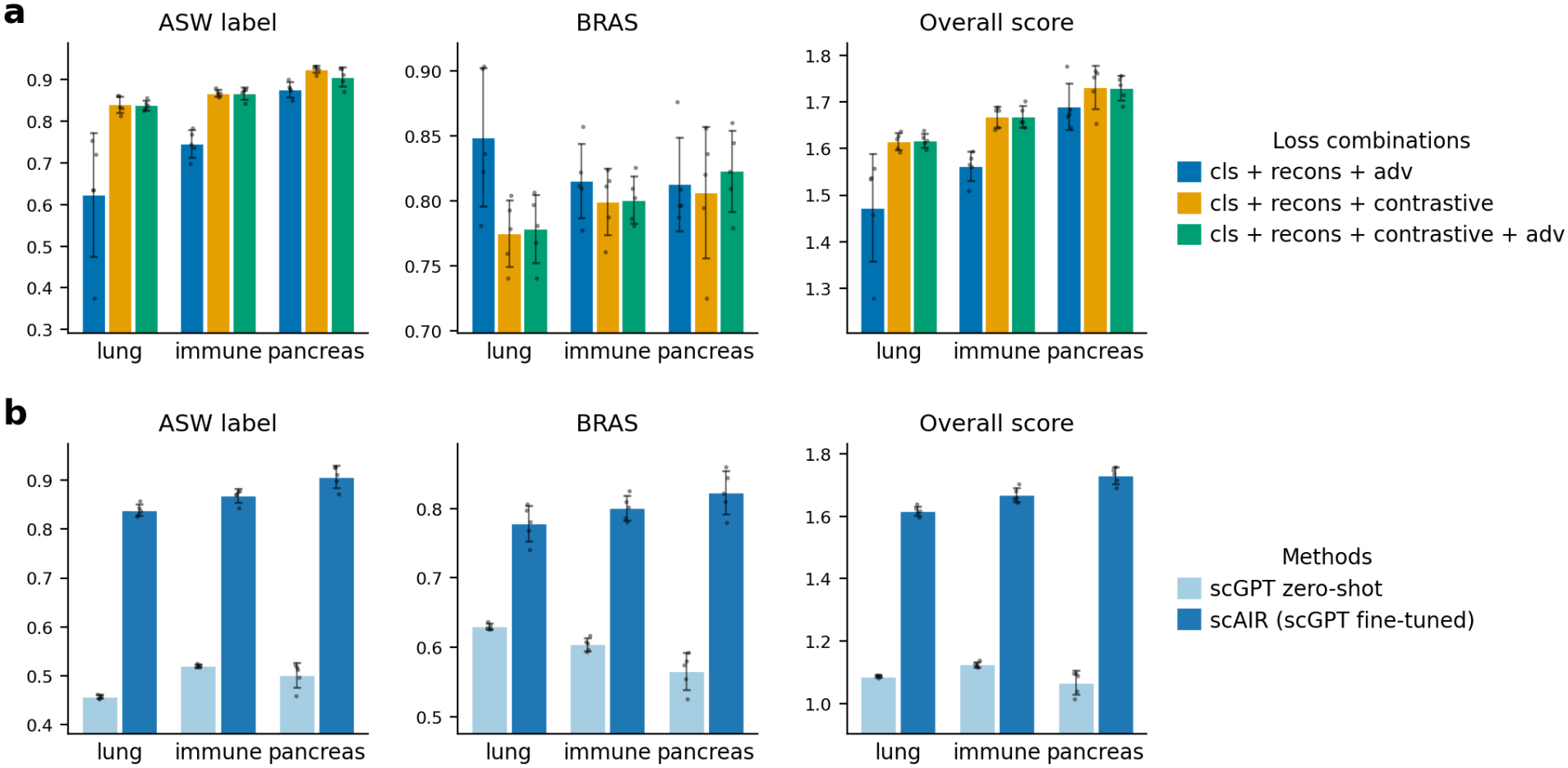
Ablation analysis and comparison of zero-shot scGPT and scGPT fine-tuned with scAIR. **(a)** Ablation analysis of the scGPT-based scAIR model on the lung, immune, and pancreas datasets. The full model, consisting of classification, reconstruction, contrastive, and adversarial objectives, was compared with variants without the contrastive or adversarial objective using ASW_label_, BRAS, and the overall integration score. **(b)** Comparison of zero-shot scGPT and scGPT fine-tuned with scAIR on the lung, immune, and pancreas datasets using ASW_label_, BRAS, and the overall integration score. Bars and error bars represent the mean and standard deviation across five folds, respectively, and individual points indicate the scores from each fold.

**Figure 4:**
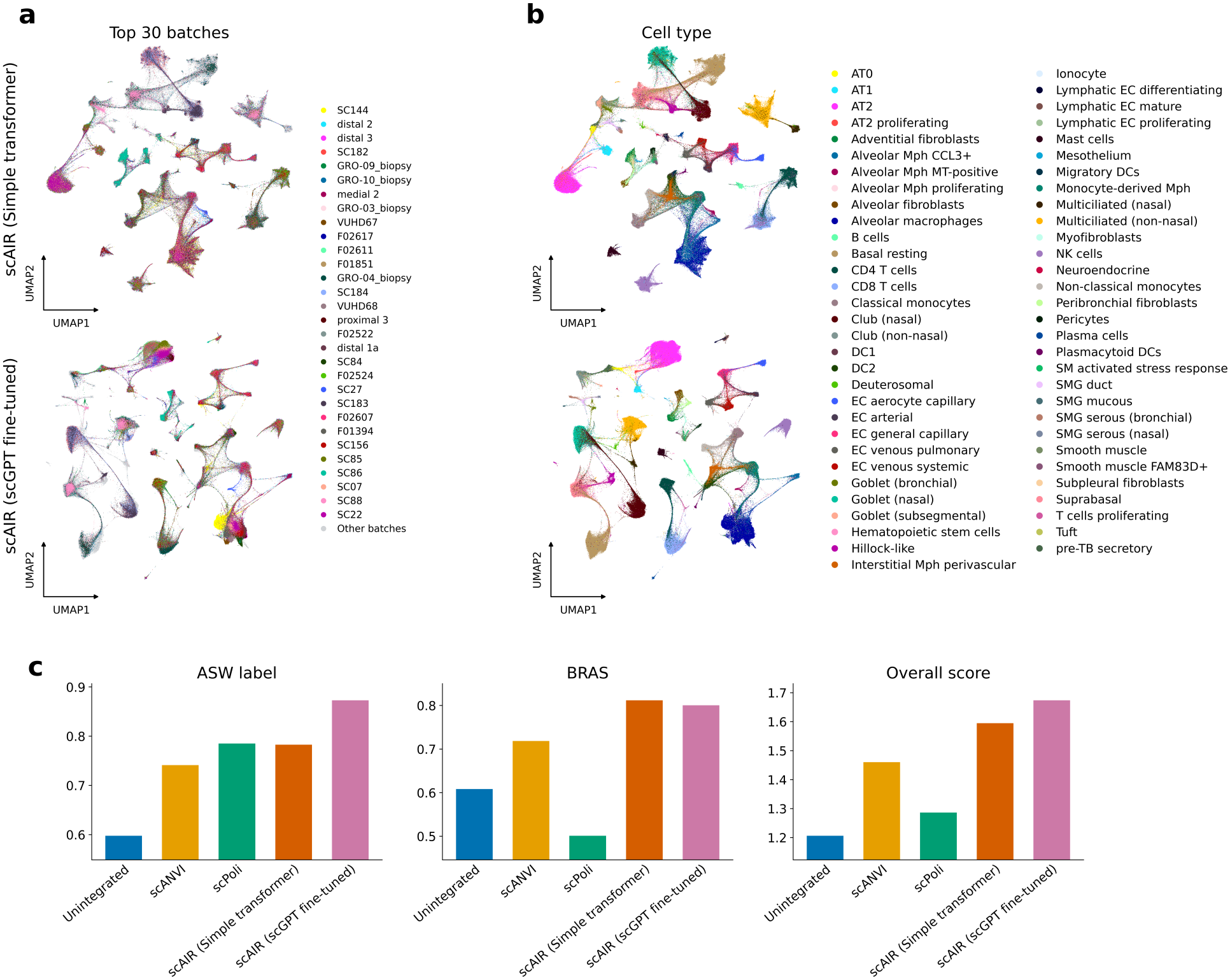
Evaluation of scAIR for large-scale cell atlas construction on the Human Lung Cell Atlas (HLCA). (**a, b**) UMAP visualizations of scAIR (Simple Transformer) (top) and scAIR (fine-tuned scGPT) (bottom), colored by the top 30 batches (**a**) and cell type (**b**). (**c**) Comparison of cell atlas integration performance across unintegrated data, scANVI, scPoli, scAIR (Simple Transformer), and scAIR (fine-tuned scGPT) using ASW_label_, BRAS, and the overall integration score. BRAS was calculated using the 166 sample-level batch labels.

### 3.2 Comparison with existing unsupervised integration methods

Beyond its supervised integration performance, scAIR was further evaluated in the unsupervised setting using reconstruction, adversarial, and cycle-consistency objectives. We compared scAIR with scCobra [22], scVI [19], scDML [20], and scDREAMER-UNSUP [21] on the same lung, immune, and pancreas benchmark datasets, using the same evaluation metrics as in the supervised setting. To ensure a fair comparison, hyperparameter optimization using Optuna [48] was performed for all compared methods within the five-fold cross-validation framework.

Across all three datasets, scAIR consistently ranked among the top two methods in overall integration performance (Table 2). It achieved the highest mean overall integration scores on the lung and immune datasets, reaching 1.408 and 1.409, respectively, and demonstrated comparable integration performance to scDREAMER-UNSUP on the pancreas dataset (1.581 vs. 1.592). Notably, scAIR consistently achieved better performance in batch correction than scDREAMER-UNSUP across all three datasets, as measured by BRAS, while maintaining competitive biological conservation.

Together, these results indicate that the proposed unsupervised learning framework effectively balances biological conservation and batch correction without incorporating cell-type annotations into its training objectives, achieving competitive integration performance across diverse benchmark datasets.

### 3.3 Ablation studies

To determine the contribution of each learning objective in our multi-objective learning framework, we conducted ablation analyses using the scGPT-based model on the lung, immune, and pancreas datasets. Starting from the full model with classification, reconstruction, contrastive, and adversarial objectives, we individually removed the contrastive and adversarial objectives to evaluate their contributions to integration performance. The resulting variants were evaluated in terms of biological conservation and batch correction using ASW_label_, BRAS, and the overall integration score.

The ablation results showed that the contrastive objective played an important role in preserving biological information (Table 3). Removing the contrastive objective markedly reduced ASW_label_ from 0.839 to 0.624 on the lung dataset, from 0.868 to 0.746 on the immune dataset, and from 0.907 to 0.877 on the pancreas dataset. Although BRAS increased on the lung and immune datasets after removing the contrastive objective, the reduction in biological conservation resulted in lower overall integration scores across all three datasets. In contrast, the adversarial objective slightly improved BRAS, with only minor changes in the overall integration score. These results suggest that, in the scGPT-based model, contrastive learning mainly contributes to biological conservation, whereas adversarial learning provides additional support for batch correction, indicating complementary roles of the two objectives.

**Table 3:** Ablation analysis of the contrastive and adversarial objectives in the scGPT-based model.

| Dataset | Configuration | ASW<sub>label</sub> | BRAS | Overall score |
|---|---|---|---|---|
| Lung | Full model | 0.839 ± 0.012 | 0.779 ± 0.026 | 1.618 ± 0.015 |
|  | w/o Contrastive | 0.624 ± 0.149 | 0.849 ± 0.053 | 1.473 ± 0.116 |
|  | w/o Adversarial | 0.840 ± 0.020 | 0.775 ± 0.026 | 1.616 ± 0.018 |
| Immune | Full model | 0.868 ± 0.014 | 0.801 ± 0.018 | 1.669 ± 0.023 |
|  | w/o Contrastive | 0.746 ± 0.033 | 0.816 ± 0.029 | 1.562 ± 0.032 |
|  | w/o Adversarial | 0.868 ± 0.009 | 0.800 ± 0.026 | 1.668 ± 0.023 |
| Pancreas | Full model | 0.907 ± 0.023 | 0.823 ± 0.031 | 1.730 ± 0.027 |
|  | w/o Contrastive | 0.877 ± 0.018 | 0.813 ± 0.036 | 1.690 ± 0.050 |
|  | w/o Adversarial | 0.925 ± 0.008 | 0.807 ± 0.051 | 1.732 ± 0.047 |

**Table 4:** Comparison of zero-shot scGPT and scGPT fine-tuned with scAIR on the lung, immune, and pancreas datasets (mean *±* std across five folds).

| Dataset | Model | ASW<sub>label</sub> | BRAS | Overall score |
|---|---|---|---|---|
| Lung | Zero-shot scGPT | 0.457 ± 0.004 | 0.630 ± 0.005 | 1.087 ± 0.004 |
|  | scAIR | **0.839 ± 0.012** | **0.779 ± 0.026** | **1.618 ± 0.015** |
| Immune | Zero-shot scGPT | 0.521 ± 0.003 | 0.604 ± 0.009 | 1.125 ± 0.009 |
|  | scAIR | **0.868 ± 0.014** | **0.801 ± 0.018** | **1.669 ± 0.023** |
| Pancreas | Zero-shot scGPT | 0.502 ± 0.026 | 0.565 ± 0.026 | 1.067 ± 0.038 |
|  | scAIR | **0.907 ± 0.023** | **0.823 ± 0.031** | **1.730 ± 0.027** |

**Table 5:** Integration performance on the HLCA core dataset. The overall integration score is calculated as the sum of ASW_label_ and BRAS. The highest score for each metric is highlighted in bold.

| Method | ASW<sub>label</sub> | BRAS | Overall score |
|---|---|---|---|
| unintegrated | 0.5984 | 0.6091 | 1.2075 |
| scANVI | 0.7420 | 0.7194 | 1.4614 |
| scPoli | 0.7859 | 0.5019 | 1.2878 |
| scAIR (Simple Transformer) | 0.7834 | **0.8127** | 1.5961 |
| scAIR (fine-tuned scGPT) | **0.8736** | 0.8013 | **1.6750** |

### 3.4 Comparison of zero-shot and fine-tuned scGPT

To examine how scAIR modifies pretrained scGPT representations for single-cell integration, we compared zero-shot scGPT with fine-tuned scGPT on the lung, immune, and pancreas datasets. Both settings were evaluated using ASW_label_, BRAS, and the overall integration score.

Fine-tuning with our multi-objective framework consistently improved integration performance across all three datasets. The overall integration score increased from 1.087 to 1.618 on the lung dataset, from 1.125 to 1.669 on the immune dataset, and from 1.067 to 1.730 on the pancreas dataset. These improvements were observed in both biological conservation and batch correction. Specifically, ASW_label_ increased from 0.457 to 0.839, 0.521 to 0.868, and 0.502 to 0.907, while BRAS increased from 0.630 to 0.779, 0.604 to 0.801, and 0.565 to 0.823 on the lung, immune, and pancreas datasets, respectively. These results indicate that the pretrained scGPT representation alone did not provide a well-aligned latent space, whereas fine-tuning with the multi-objective framework produced a more consistent and comparable latent representation across different batches.

### 3.5 scAIR enables large-scale cell atlas integration

To evaluate scAIR for large-scale cell atlas integration, we compared the Simple Transformer and fine-tuned scGPT versions of scAIR with scANVI and scPoli on the HLCA core dataset. The HLCA core dataset comprises 584,944 cells across 166 batches and 61 annotated cell types [23], making it substantially larger and more heterogeneous than the previous three benchmark datasets. Both the Simple Transformer and fine-tuned scGPT versions of scAIR achieved higher overall integration scores than scANVI (1.4614) and scPoli (1.2878). Specifically, the Simple Transformer version achieved an overall integration score of 1.5961, while the fine-tuned scGPT version further increased the score to 1.6750.

Both scAIR versions achieved higher BRAS scores than scANVI and scPoli, suggesting improved cross-batch alignment in the integrated cell atlas representation. In terms of biological conservation, the Simple Transformer outperformed scANVI (ASW_label_: 0.7834 vs. 0.7420), while the fine-tuned scGPT further improved the score to 0.8736. Meanwhile, BRAS scores remained similar between the Simple Transformer and fine-tuned scGPT (0.8127 and 0.8013, respectively). The improvement in biological conservation with fine-tuned scGPT was also observed on the lung, immune, and pancreas datasets, suggesting that the pretrained scGPT encoder may help preserve cell-type identities during integration. Together, these results demonstrate that scAIR can integrate large-scale, heterogeneous single-cell data into a unified cell atlas representation while preserving biologically meaningful cell-type structure.

## 4 Discussion

We developed scAIR, a Transformer-based framework for single-cell atlas integration through batch-invariant representation learning. In the supervised setting, scAIR combines classification, reconstruction, contrastive, and adversarial objectives to preserve cell-type structure while reducing batch-associated variation. Across the lung, immune, and pancreas benchmarks, scGPT-based scAIR achieved the highest overall integration scores among the compared supervised methods, primarily through higher annotated cell-type separation. The unsupervised configuration achieved competitive overall scores without using cell-type annotations during training. Application to the HLCA core dataset further demonstrated the feasibility of integrating more than half a million cells across 166 samples.

The performance of scAIR may be attributed to the complementary roles of its learning objectives. Single-cell integration requires reducing batch-associated variation while retaining biologically meaningful differences among cell populations, making it difficult for a single optimization objective to address both requirements simultaneously. To address these challenges, scAIR combines classification and reconstruction objectives to retain cell-type-discriminative and transcriptomic information, respectively, while contrastive and adversarial objectives promote cross-batch alignment and reduce batch-associated variation. In the ablation study, removing the contrastive objective substantially decreased ASW_label_, particularly in the lung and immune datasets, suggesting that contrastive learning plays an important role in biological conservation. By comparison, removing the adversarial objective led to a slight decrease in BRAS, suggesting that adversarial learning may contribute to batch correction. Together, these findings suggest that the complementary learning objectives of scAIR help balance biological conservation and batch correction in the latent representation.

Beyond the contributions of individual learning objectives, the choice of encoder backbone also influenced biological conservation in the integrated representation. Across the lung, immune, and pancreas datasets, scGPT-based scAIR consistently achieved higher ASW_label_ scores than Simple Transformer-based scAIR, suggesting that the pretrained scGPT encoder may provide biologically informative representations that help preserve cell-type identities during integration, although the larger model size of scGPT (51.9 M vs. 0.67 M parameters) may also contribute to its higher biological conservation scores. However, zero-shot scGPT showed substantially lower integration performance than scGPT-based scAIR, indicating that pretrained representations alone do not ensure effective cross-batch integration. These findings suggest that pretrained scGPT may provide useful prior biological knowledge for bio-conservation, while task-specific fine-tuning is important for learning a well-integrated latent representation.

The unsupervised configuration extends scAIR to datasets without cell-type annotations by replacing classification and supervised contrastive learning with cycle consistency. This objective encourages stability of each cell’s representation after decoding under an alternative batch condition and re-encoding the generated expression profile. Unsupervised scAIR achieved overall scores close to those of scDREAMER-UNSUP across the three benchmarks, with small numerical advantages on lung and immune and a lower score on pancreas. These findings support its applicability without cell-type supervision, although the contribution of cycle consistency requires dedicated ablation analysis.

The HLCA experiment further demonstrated the applicability of scAIR to large-scale cell atlas construction. Integrating heterogeneous data across studies and samples requires effective batch correction while preserving fine-grained cell-type identities. The results show that both versions of scAIR achieve higher BRAS scores than scANVI and scPoli while preserving cell-type structure. In scAIR, the reconstruction objective uses a batch-conditional decoder to reduce batch-associated variation, while the contrastive and adversarial objectives promote cross-batch alignment. The improved batch correction observed on HLCA may be attributed to the complementary effects of these objectives. However, their individual contributions in this experiment remain to be established. Simple Transformer-based scAIR outperformed scANVI and scPoli, demonstrating that scAIR can effectively integrate the large and heterogeneous HLCA dataset using a lightweight encoder. Given its smaller encoder, Simple Transformer-based scAIR may be a practical option for cell atlas construction when computational resources are limited. scGPT-based scAIR further improved biological conservation while maintaining comparable batch correction. This improvement may reflect prior knowledge of gene-expression relationships acquired during large-scale pretraining, providing a biologically informed starting point for task-specific fine-tuning. Our method will be helpful for constructing unified cell atlases from large, heterogeneous datasets, providing a reference map for the systematic characterization of cellular diversity.

In future work, we aim to incorporate hierarchical cell-type relationships from the Cell Ontology into the learning objectives of scAIR [49, 50]. This extension could help preserve parent–child relationships among cell types in the integrated cell representation, rather than treating all cell types as categories at the same hierarchical level, facilitating the integration of datasets annotated at different levels of cell-type resolution into a common cell atlas.

## 5 Conclusion

scAIR is a Transformer-based representation learning framework for single-cell atlas integration that combines complementary learning objectives to reduce batch-associated variation while preserving cell-type structure. scAIR provides both supervised and unsupervised versions, enabling integration of datasets with or without cell-type annotations. The benchmark results and large-scale HLCA analysis support scAIR as a practical framework for constructing unified cell atlases from different datasets and studies.

## 7 Data availability

The lung, immune, and pancreas public benchmark datasets curated by Luecken et al. [15] are available from Figshare at https://doi.org/10.6084/m9.figshare.12420968. The Human Lung Cell Atlas (HLCA) core dataset [23] is available from CZ CELLxGENE Discover at https://cellxgene.cziscience.com/collections/6f6d381a-7701-4781-935c-db10d30de293.

## 8 Author contributions statement

G.-T. Liu performed the experiments, preprocessed and analyzed the data, and wrote the manuscript. Y.-H. Hsiao conducted experiments and contributed to manuscript preparation. J. T.-Y. Liu conceptualized and supervised the study. All authors approved the final manuscript.

## 9 Acknowledgments

This work was supported by the Yushan Fellow Program and, in part, by the Center for Advanced Computing and Imaging in Biomedicine (NTU-115L900703) through the Featured Areas Research Center Program under the Higher Education Sprout Project, both funded by the Ministry of Education (MOE), Taiwan.

## Supplementary Information

### S1 Data preprocessing

For model input preparation, we followed the preprocessing pipeline in the scGPT model [26]. First, we filtered out genes that were not included in the predefined gene-token vocabulary of the pretrained scGPT model and removed genes with a total expression count below 3 across all cells. After gene filtering, the expression values in each cell were normalized to a total count of 10,000. For datasets containing raw counts, we further applied a log(1 + *x*) transformation to the normalized values. We subsequently selected 1,000 highly variable genes (HVGs) as input features for scAIR.

Expression values were then discretized into *N*_bins_ bins using the cell-wise value-binning strategy adopted from the scGPT model[26]. The binning procedure reshapes gene expression distributions across cells to a unified scale, partially reducing technical batch effects at the preprocessing stage. The resulting binned expression values, together with their corresponding gene tokens, were used as the input for model training.

### S2 Transformer encoder

We first implemented scAIR with a lightweight Transformer encoder trained from scratch. The Simple Transformer uses the same gene tokenization and expression-value binning process as the scGPT model [26], while all encoder parameters were randomly initialized.

For each cell *i*, the model receives a sequence of gene tokens **g**^(*i*)^ and their corresponding binned expression values **x**^(*i*)^. The gene tokens and expression values were independently mapped to *D*-dimensional learnable embeddings:

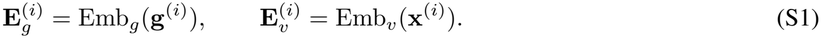

The gene and value embeddings were then combined by element-wise addition, followed by layer normalization and dropout to form the input representation:

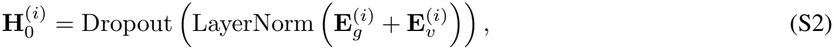

where 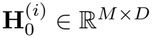, *M* denotes the number of input tokens, and *D* is the embedding dimension. In our implementation, *D* was set to 128.

We use the self-attention transformer architecture to construct the Simple Transformer encoder [51]. The encoder consists of four Transformer layers with four attention heads. In each Transformer layer *l*, learnable linear projections were applied to the input representation to obtain the query, key, and value matrices:

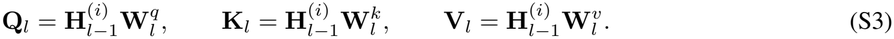

where 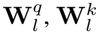, and 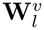 are learnable projection matrices. For each attention head, the scaled dot-product attention is computed as

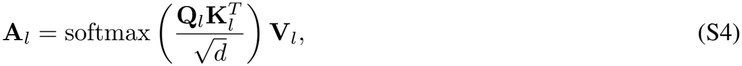

where *d* denotes the dimension of each attention head. The outputs of the four attention heads are concatenated and projected to obtain the multi-head attention output.

The multi-head attention output was followed by a feed-forward network with a hidden dimension of 256 and GELU activation. Each Transformer layer applied residual connections, layer normalization, and a dropout rate of 0.2. A special

`<cls>` token was added at the beginning of the input sequence. After the final Transformer layer, the representation at the `<cls>` token position was used as the cell representation **z**_*i*_ ∈ ℝ^128^ for subsequent learning objectives in scAIR.

To evaluate whether a pretrained foundation-model encoder could further improve single-cell integration, we adopted the pretrained scGPT foundation model as an alternative encoder for scAIR [26]. The scGPT encoder is composed of stacked Transformer blocks that use multi-head self-attention to learn gene-gene and gene-cell relationships. The encoder consists of 12 Transformer layers with an embedding dimension of 512 and 8 attention heads. For each cell *i*, the cell representation produced by the scGPT encoder was denoted as **z**_*i*_ ∈ ℝ^512^ and used as the latent representation for subsequent learning objectives.

**Table S1:** Architecture comparison between the pretrained scGPT and Simple Transformer.

| **Configuration** | **scGPT** | **Simple Transformer** |
|---|---|---|
| Pretraining | Yes | No |
| Transformer layers | 12 | 4 |
| Attention heads | 8 | 4 |
| Embedding dimension | 512 | 128 |
| Feed-forward dimension | 512 | 256 |
| Cell representation | <cls> token | <cls> token |
| Transformer parameters | 51.9 M | 0.67 M |

### S3 Hyperparameter search

We performed five-fold cross-validation to select hyperparameters and evaluate scAIR. In each fold, one fold (20%) was held out as the test set, while the remaining four folds were further split into training and validation sets, corresponding to 65% and 15% of the entire dataset, respectively.

Hyperparameter optimization was performed independently within each fold by using Optuna [48]. For each fold, an independent Optuna study was conducted over the predefined search space summarized in Table S2. Each study consisted of 30 trials, with hyperparameter values sampled using the Tree-structured Parzen Estimator (TPE) sampler. In each trial, Optuna sampled a set of hyperparameters from the search space, and we trained the model on the training set and evaluated it on the validation set. For both validation and test evaluation, the score was calculated as the sum of ASW label and BRAS.

We selected the set of hyperparameters that yielded the highest validation score and then used these to evaluate on the test set and calculated the final score as the mean and standard deviation of the test scores across the five folds.

For the baseline methods, we employed the same approach to perform the hyperparameter search. The hyperparameter search spaces are listed in Table S3. All other hyperparameters were set to their respective default values.

For the HLCA experiment, we used a fixed hyperparameter configuration derived by averaging the optimal hyperparameter values obtained from the lung, immune, and pancreas benchmark datasets, without performing additional hyperparameter optimization on the HLCA core dataset.

**Table S2:**
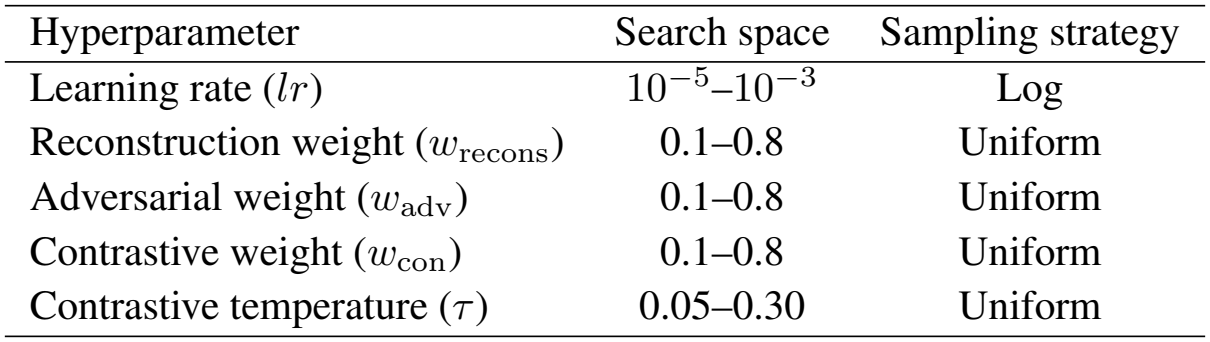
Hyperparameter search space used for scAIR model optimization.

| Hyperparameter | Search space | Sampling strategy |
|---|---|---|
| Learning rate (*lr*) | 10<sup>−5</sup>–10<sup>−3</sup> | Log |
| Reconstruction weight (*w*<sub>recons</sub>) | 0.1–0.8 | Uniform |
| Adversarial weight (*w*<sub>adv</sub>) | 0.1–0.8 | Uniform |
| Contrastive weight (*w*<sub>con</sub>) | 0.1–0.8 | Uniform |
| Contrastive temperature (*τ*) | 0.05–0.30 | Uniform |

### S4 Benchmarks

In the supervised benchmark, we compared scAIR with scANVI [25], scPoli [24], and scDREAMER-SUP [21]. These three baseline methods followed the same five-fold cross-validation procedure as scAIR, using identical training, validation, and test sets. For each fold, hyperparameter optimization was performed using Optuna based on the validation set.

In the unsupervised benchmark, we compared the unsupervised version of scAIR with scCobra [22], scVI [19], scDML [20], and scDREAMER-UNSUP [21]. All methods in this comparison were trained without any cell-type labels. For methods supporting inference on unseen cells (scVI, scDREAMER-UNSUP, and scAIR), models were trained on the training subsets and evaluated on held-out test cells, whereas scCobra and scDML were applied to the full datasets, with performance evaluated on the corresponding test subsets.

**Table S3:**
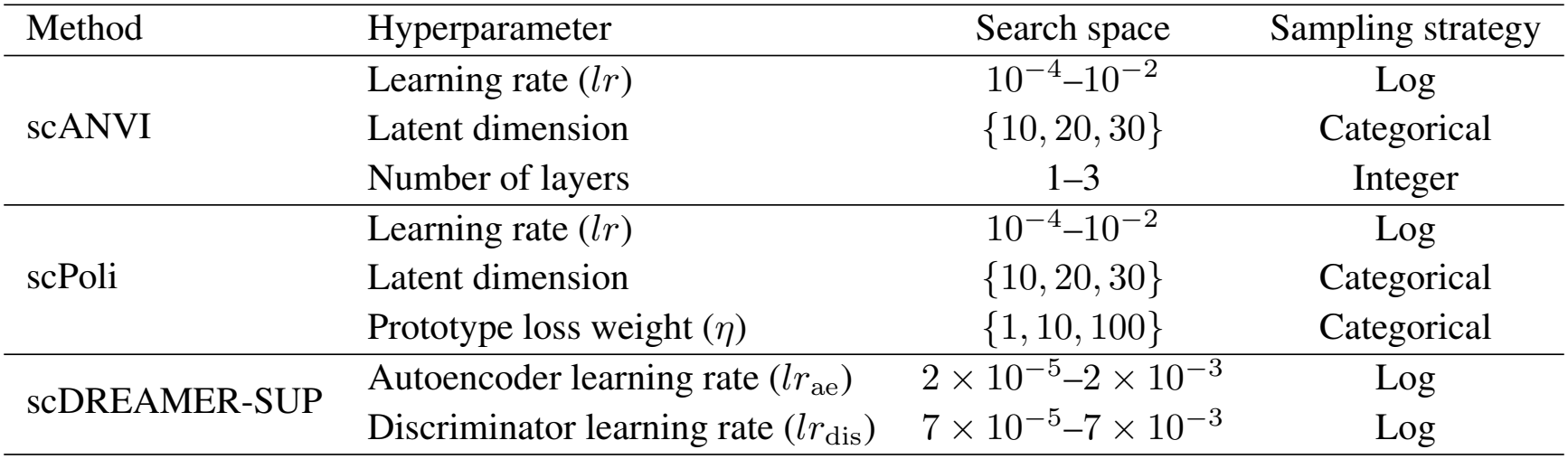
Hyperparameter search spaces used for baseline method optimization.

To ensure consistent evaluation, we used the same five test folds from our cross-validation setup to compute the evaluation metrics. We used the cell-type annotations to evaluate the resulting representations.

The HLCA experiment was designed to evaluate the applicability of scAIR to large-scale cell atlas construction. Both versions of scAIR, scANVI, and scPoli were trained on the full HLCA core dataset using the same batch labels and cell-type annotations. Integration performance was evaluated on the full dataset.

### S5 Metrics

We evaluated the quality of data integration using the scib-metrics package (v 0.5.5). The scIB benchmark provides a standardized framework for evaluating single-cell data integration in terms of biological conservation and batch-effect removal [15]. In this study, we used cell-type Average Silhouette Width (ASW_label_) to evaluate the preservation of cell-type structure and Batch Removal Adapted Silhouette (BRAS) to evaluate batch-effect removal.

#### S5.1 Cell-type average Silhouette width

We used the cell-type Average Silhouette Width (ASW_label_) to evaluate the preservation of cell-type structure. The silhouette width evaluates the quality and separation of cell clusters and is defined by the within-cluster distance and the distance to the closest cluster [52].

For each cell *i, a*_*i*_ denotes the mean distance to other cells in the same cluster, representing the within-cluster distance. In contrast, *b*_*i*_ denotes the mean distance to cells in the closest other cell-type cluster, representing the between-cluster distance. The silhouette can be written as

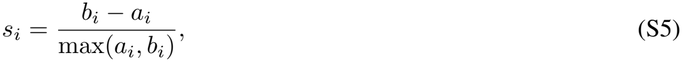

The cell-type Average Silhouette Width was computed on cell-type labels and scaled to the range [0, 1] using the following equation:

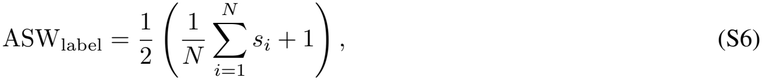

where *N* is the total number of cells.

A higher ASW label indicates better conservation of biological cell-type structure.

#### S5.2 Batch-removal-adapted silhouette

Batch average silhouette width (batch ASW) evaluates batch mixing within each cell type, as proposed in the scIB paper [15]. For a cell type label *j* with |*C*_*j*_| cells, the scaled batch ASW is defined as

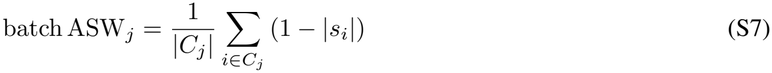

The final batch ASW score is the average of batch ASW across all cell types:

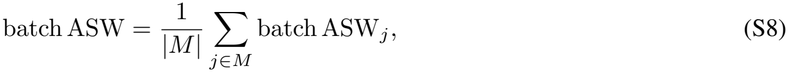

where *M* denotes the set of cell type labels.

However, batch ASW can yield high scores even when some batches are not well mixed, because between-cluster distance (*b*_*i*_) considers only the nearest other batch. This nearest-cluster limitation can therefore lead to an overestimation of batch effect removal [47]. Accordingly, we decided to use Batch-removal-adapted silhouette (BRAS) as the metric for evaluating batch correction.

BRAS addresses this limitation by modifying the between-cluster distance (*b*_*i*_) to the mean distance between a cell *i* and all other cells in any other cluster [47]. For each cell type *j*, the BRAS score is calculated as

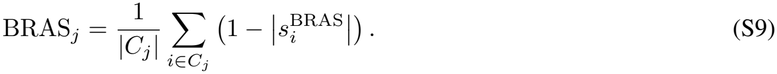

where 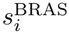 denotes the modified batch silhouette score of cell *i*, calculated using the modified between-cluster distance.

The final BRAS score is obtained by averaging across cell types:

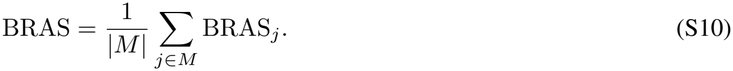

BRAS ranges from 0 to 1, with higher values indicating better batch mixing.

### Supplementary Results

**Figure S1:**
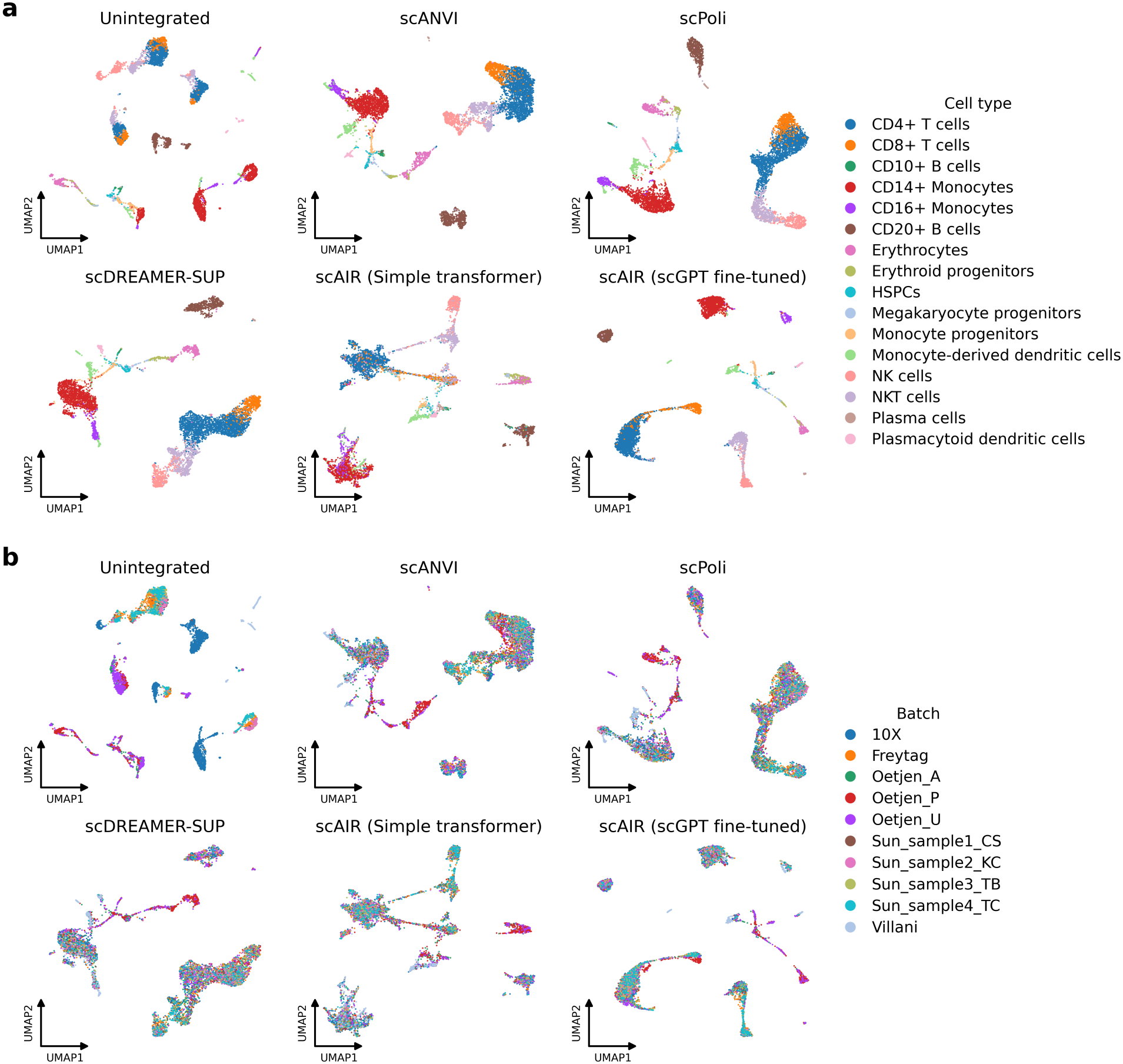
UMAP visualizations of supervised single-cell integration on the immune dataset. **(a)** UMAP visualizations of the fold 1 test set of the immune dataset, colored by cell type, for the unintegrated data, scANVI, scPoli, scDREAMER-SUP, Simple Transformer-based scAIR, and scGPT-based scAIR. **(b)** Corresponding UMAP visualizations colored by batch.

**Figure S2:**
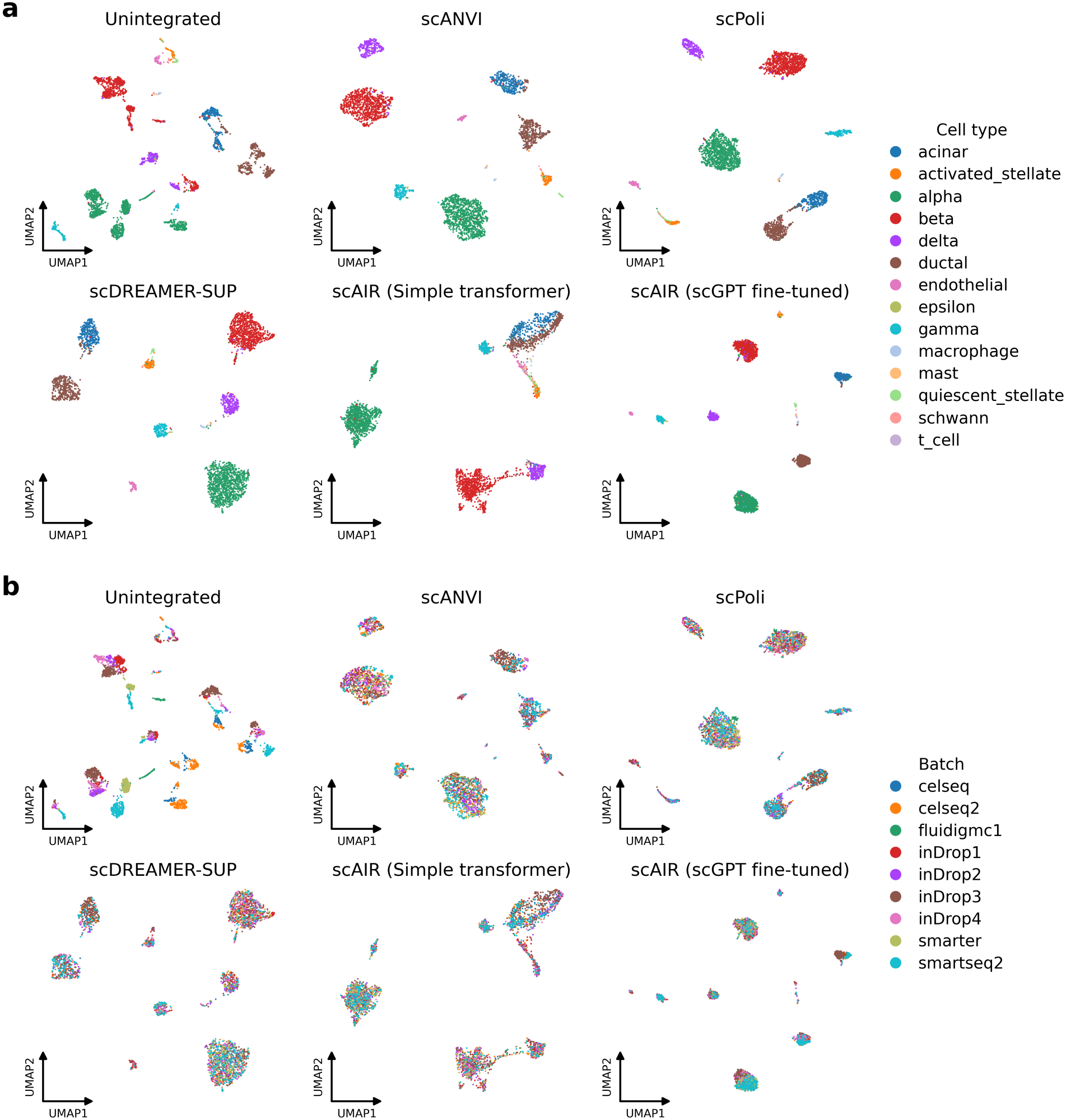
UMAP visualizations of supervised single-cell integration on the pancreas dataset. **(a)** UMAP visualizations of the fold 1 test set of the pancreas dataset, colored by cell type, for the unintegrated data, scANVI, scPoli, scDREAMER-SUP, Simple Transformer-based scAIR, and scGPT-based scAIR. **(b)** Corresponding UMAP visualizations colored by batch.

**Figure S3:**
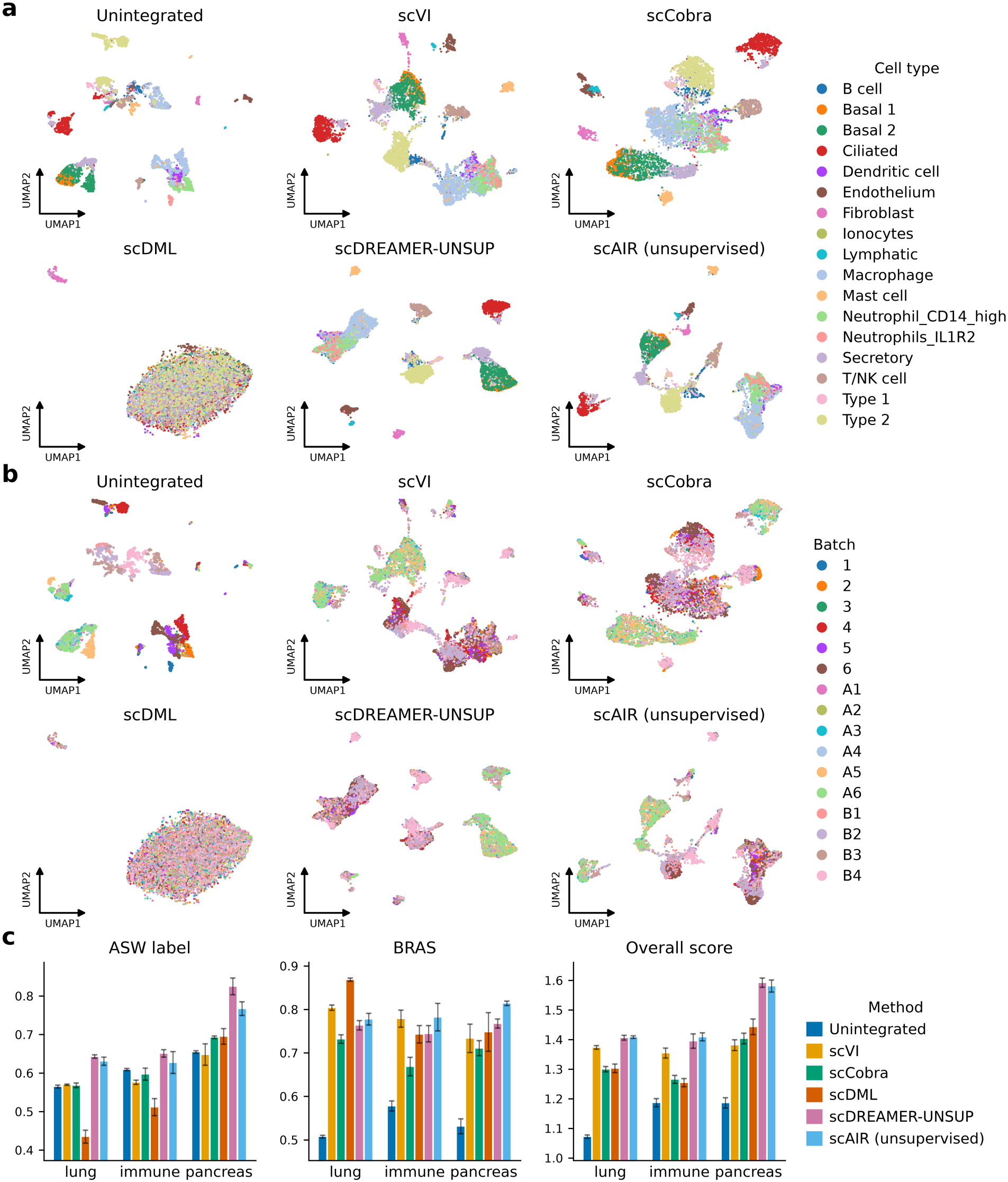
Comparison of unsupervised scAIR with existing single-cell integration methods on the lung dataset. **(a)** UMAP visualizations of the Fold 1 evaluation subset of the lung dataset, colored by cell type, for the unintegrated data, scVI, scCobra, scDML, scDREAMER-UNSUP, and scAIR (unsupervised). **(b)** Corresponding UMAP visualizations colored by batch. **(c)** Quantitative comparison of integration performance across the lung, immune, and pancreas datasets using ASW_label_, BRAS, and the overall integration score. Bars and error bars represent the mean and standard deviation across five folds, respectively.

**Figure S4:**
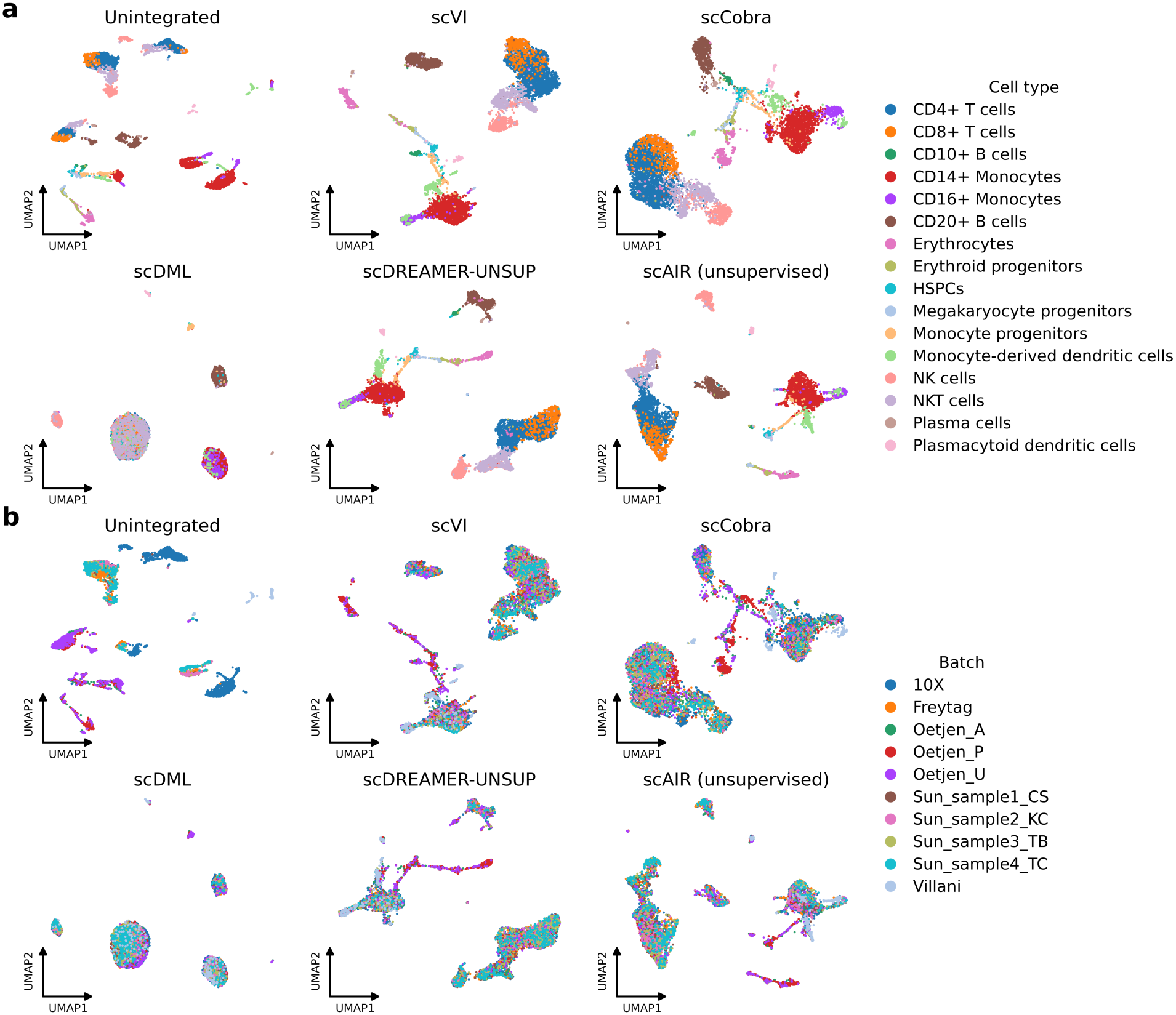
UMAP visualizations of unsupervised single-cell integration on the immune dataset. **(a)** UMAP visualizations of the Fold 1 evaluation subset of the immune dataset, colored by cell type, for the unintegrated data, scVI, scCobra, scDML, scDREAMER-UNSUP, and scAIR (unsupervised). **(b)** Corresponding UMAP visualizations colored by batch.

**Figure S5:**
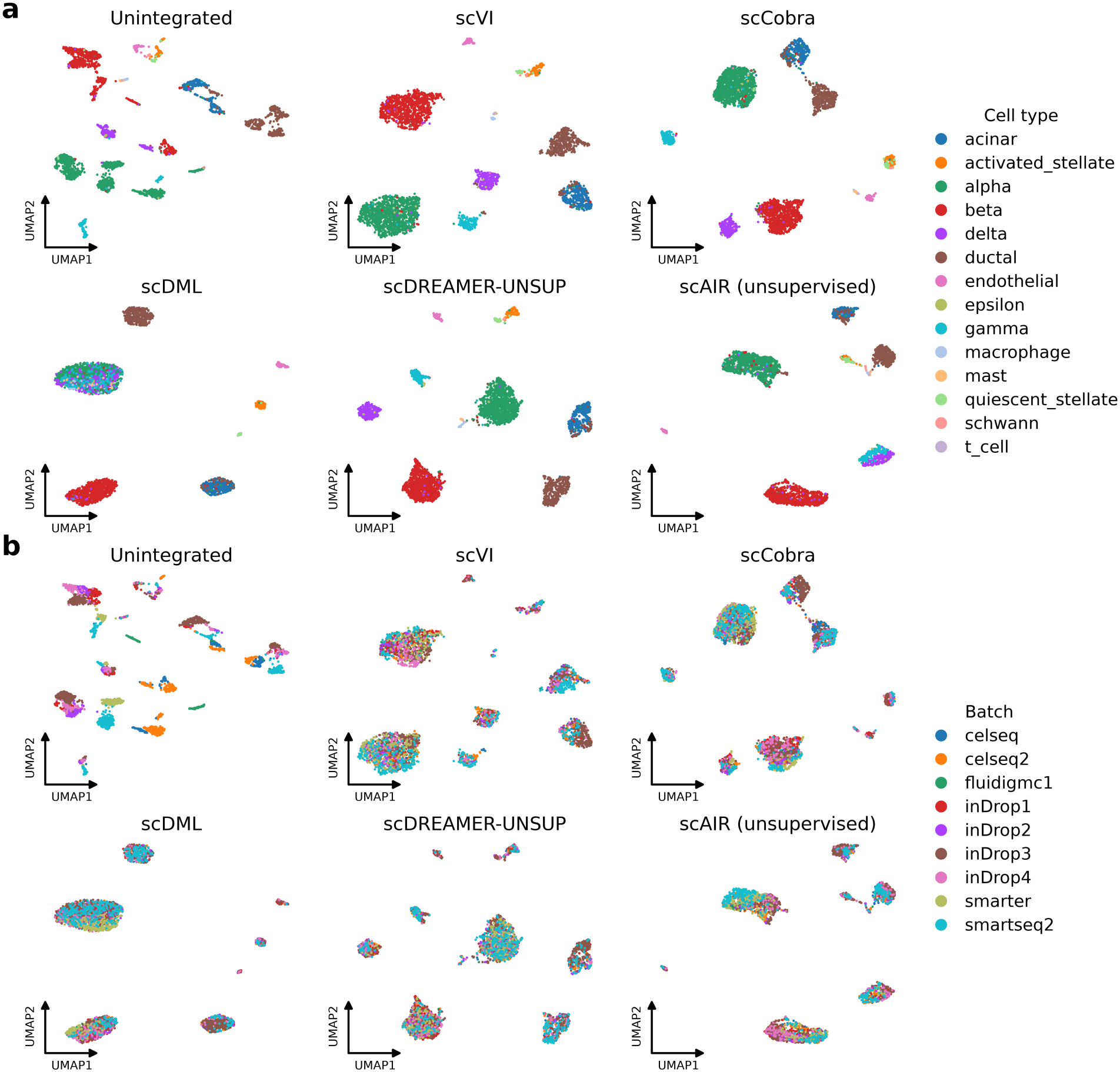
UMAP visualizations of unsupervised single-cell integration on the pancreas dataset. **(a)** UMAP visualizations of the Fold 1 evaluation subset of the pancreas dataset, colored by cell type, for the unintegrated data, scVI, scCobra, scDML, scDREAMER-UNSUP, and scAIR (unsupervised). **(b)** Corresponding UMAP visualizations colored by batch.

